# Phylo-Framework: A web platform for integrated execution and inspection of B-cell receptor lineage-reconstruction methods

**DOI:** 10.64898/2026.12.18.775197

**Authors:** Kiana Hashemi, Reza Hassanzadeh, Nika Abdollahi, Changiz Eslahchi

## Abstract

B-cell receptor lineage reconstruction supports studies of antibody diversification, but applying several methods can require separate software environments, input preparation and output inspection. We present Phylo-Framework, a containerized web platform integrating GCtree, ClonalTree, Dowser and BrepPhylo. Users upload annotated repertoire data once, select methods and parameters, and inspect reconstructions through a shared viewer. The platform prepares method-specific inputs, queues analyses, retains datasets for reuse and records execution provenance. Across three single-clonal-family datasets and 12 dataset–method configurations, framework-exported trees agreed with independent executions in rooted topology, and in branch lengths within a tolerance of 10^−6^. Repeated runs produced byte-identical exported trees, and all 32 tested malformed inputs were rejected before inference. In a comparison involving one participant, the platform reduced active work for the first multi-method analysis, whereas re-running completed scripts was faster for repeated use. A case study of post-influenza-vaccination clones illustrated how shared inspection and sequence tracing reveal differences in the representation of identical sequences carrying different isotypes. These results support coordinated execution and inspection under the tested conditions, without establishing the biological accuracy of inferred histories. Phylo-Framework is released under the MIT licence at https://github.com/ComputImm/Phylo-Framework. It runs with Docker Compose and was tested on macOS and Linux; Apple-silicon execution of the R services uses x86-64 emulation. A hosted demonstration is available at https://phylo.computimm.com/, and support is provided through the repository’s issue tracker.

**Author summary:** When the immune system responds to an infection or a vaccine, antibody-producing B cells accumulate mutations and diversify, and the history of a single clone can be reconstructed from the sequences sampled from it. Several programs reconstruct such histories, each with its own assumptions, so researchers often want to apply more than one. Doing so is laborious: the programs run in different software environments, expect different input layouts and report results in different formats, so a researcher must maintain several environments, write scripts to connect them and track which dataset, program and settings produced each tree. We developed Phylo-Framework, a web platform that runs four established programs behind one interface. A researcher uploads an annotated dataset once, chooses programs and settings, and inspects the resulting trees together, including a search that locates the same sampled sequence in each tree. We confirmed that the platform returns what the underlying programs produce, and we used it to examine how each program represents antibody class switching in clones sampled after influenza vaccination. Phylo-Framework is open-source software for researchers who want to compare several reconstructions of the same B-cell clone without building a separate workflow for each program.

## Introduction

Somatic hypermutation and selection in germinal centres diversify the B-cell receptor sequences of a clone [1]. Lineage reconstruction uses this variation to infer relationships among the sampled sequences of a clonal family, and supports studies of affinity maturation, class switching and responses to vaccination [2, 3]. The inferred trees are hypotheses about cell histories: they depend on the method, the input representation and the analytical settings.

Several methods address this problem with different models. GCtree ranks maximum-parsimony trees with a branching-process likelihood that uses genotype abundance [4]. ClonalTree builds abundance-aware minimum spanning trees [5], and GLaMST grows lineage trees with related heuristics [6]. Dowser provides maximum-parsimony and maximum-likelihood reconstruction together with analyses of migration, differentiation and class-switch recombination [7]; BrepPhylo provides lineage reconstruction and class-switch analysis [8]; and TRIBAL incorporates isotypes into inference [9].

Because these methods make different assumptions and may represent lineages differently, comparing their outputs can help researchers identify features that vary across reconstructions. Such differences must be interpreted in light of the inputs and analytical settings used by each method. These lineage-reconstruction methods rely on annotated repertoire data as input. Preparing such data involves processing sequencing reads, assigning relevant annotations and identifying clonal families. Community standards and software workflows support these steps. The Adaptive Immune Receptor Repertoire (AIRR) Rearrangement schema [10] and the MiAIRR standard [11] define annotated sequence fields and study metadata. Change-O and the Immcantation suite [12], nf-core/airrflow [13] and bcRflow [14] support the preparation of annotated, clonally grouped repertoire data. Resources such as iReceptor [15] and OGRDB/VDJbase [16] support the sharing of repertoire and germline data. Guidance for reproducible AIRR-seq analysis also emphasizes recording data preparation and analytical choices [17]. Although these resources support repertoire analysis, applying several lineage-reconstruction methods to a shared dataset and inspecting their outputs together can still require additional coordination and custom scripting (Table A in S1 Text).

In particular, repertoire data provided in the AIRR Rearrangement format may still need method-specific preparation before they can be used for lineage reconstruction. GCtree, ClonalTree, Dowser and BrepPhylo differ in their software dependencies, accepted formats, required fields, parameter interfaces and outputs. Researchers may need to prepare method-specific inputs, maintain separate environments and track the dataset, method and parameters associated with each result. They must also interpret outputs that may represent alignments, roots, inferred ancestors and collapsed genotypes differently. Locating the same sampled sequence across several trees can add further work, particularly when identifiers are represented differently or stored in separate mapping files. Coordinating these steps can require manual file handling and custom scripting.

Here we present Phylo-Framework, a containerized web platform that integrates GCtree, ClonalTree, Dowser and BrepPhylo in a shared execution and inspection workflow. Users upload a dataset once, select methods and parameters, and submit analyses to a managed queue. The platform prepares method-specific inputs without inferring missing biological annotations, runs the tools in isolated services, sends email notifications, and retains datasets and results for reuse. A Unified Result Model (URM) organizes the outputs for side-by-side inspection, identifier tracing and provenance. The framework does not change the underlying inference algorithms.

We evaluate agreement between integrated and independent tool execution, examine queue handling, invalid inputs and repeatability, and compare the work required for framework-based and direct execution. We also apply the platform to inspect the isotype structure of B-cell clones sampled after vaccination.

## Design and implementation

### Architecture and analysis workflow

Phylo-Framework comprises a web interface, an orchestrator, a database, object storage and four containerized method services (Fig 1). The Next.js interface supports dataset upload, parameter selection and result inspection. A FastAPI orchestrator coordinates execution; PostgreSQL stores analysis records, and S3-compatible storage holds datasets and artifacts. GCtree and ClonalTree use Python/FastAPI services, while Dowser and BrepPhylo use R/plumber. All services expose a shared asynchronous job interface. JSON Schema contracts define parameters and result structures and generate the parameter forms. Architecture and parameter specifications are detailed in S1 Text (Fig A; Table C).

**Fig 1.**
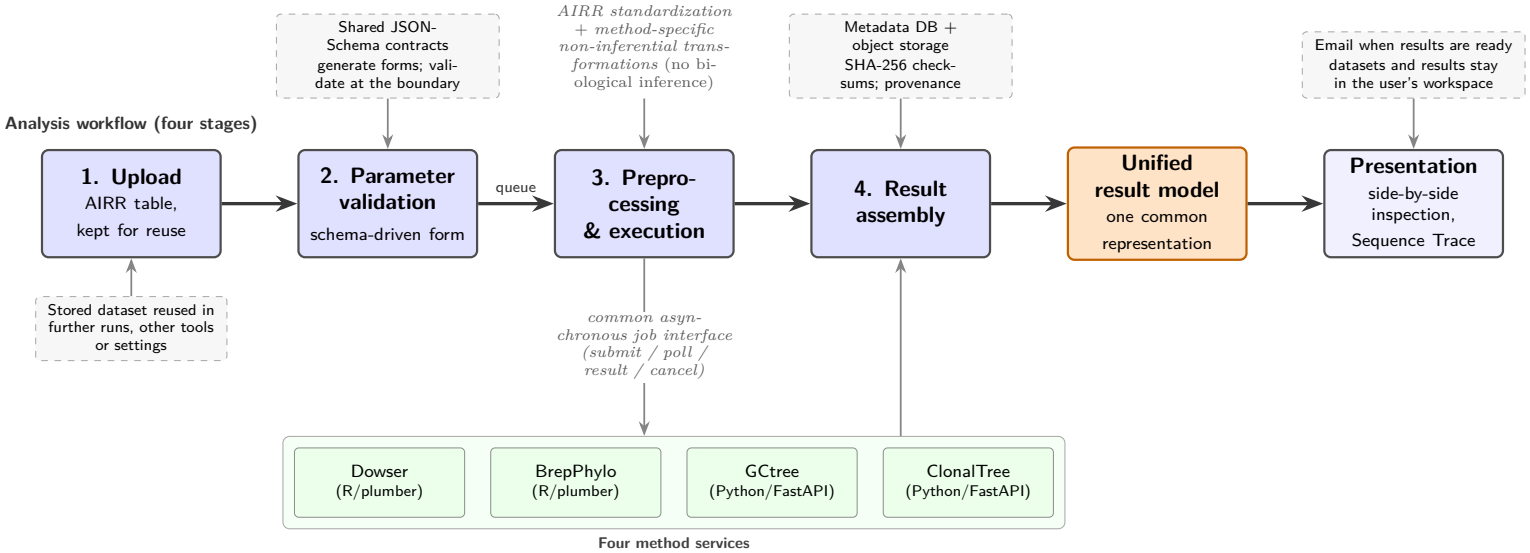
Analysis workflow of Phylo-Framework. A user uploads a dataset, which is stored for reuse across methods and parameter settings. For each run, the web form checks the parameters against the method’s schema, the analysis is queued, and the platform then validates and prepares the method-specific input and executes the selected tool. The outputs are organized in the Unified Result Model for visualization, sequence tracing and download. The user is notified by email when the run finishes or fails. Parameters, preprocessing steps and execution metadata are recorded for each run.

Each run links a stored dataset to one method and its parameters. Analyses are queued, with one active run per user and concurrent execution across users when service capacity permits; by default a user may start five runs per hour with up to five waiting. Completed and failed runs generate email notifications. Uploaded datasets remain available until deleted; result files are retained for 60 days by default. Scheduling and retention mechanisms are detailed in S1 Text (Fig B).

### Input preparation and validation

The shared workflow accepts annotated AIRR Rearrangement tables [10]. For each run, the platform prepares a working copy according to the selected method’s requirements. Supported operations include delimiter normalization, column-name mapping and format conversion, such as extracting aligned sequences into FASTA for GCtree. Invalid inputs and unsupported conversions are rejected, and applied steps are logged. The framework does not infer missing V(D)J assignments, clonal membership, productivity or input alignments; required annotations must be supplied upstream. Method-specific formats, required fields and validation rules are documented in S1 Text (Tables B and D).

### Result integration, sequence tracing and provenance

The services execute the underlying reconstruction tools and return their native outputs [4, 5, 7, 8]. The orchestrator assembles these into a Unified Result Model (URM), comprising trees, node attributes, identifier mappings, run metadata and artifact descriptors. Shared fields support the common viewer while method-specific information is retained separately (Table E in S1 Text). The URM standardizes output organization, not biological interpretation: it does not reconcile differences in rooting, ancestral states or alignment, or calculate agreement between trees.

Sequence Trace searches node identifiers and highlights matched nodes and their root-to-node paths. GCtree can encode several collapsed identifiers within a node label. Dowser and ClonalTree instead store non-representative members in separate mapping artifacts, which the current matcher does not directly search. Those identifiers remain accessible in downloaded outputs (Section 2.8 in S1 Text).

Run results record parameters, preprocessing, timestamps, framework and container identities, available tool versions and artifact checksums (Table F in S1 Text). Version and preprocessing records expire with the results; run parameters and artifact checksums remain. Installation, test data and reproduction instructions are provided in S1 Text.

## Results

The evaluation used Phylo-Framework v3.0.0. Three single-clonal-family datasets containing 16, 43 and 236 sequences were each uploaded once and analysed with all four methods, yielding 12 dataset–method configurations. Two datasets were simulated germinal-centre lineages; the third was a clone from a public vaccination dataset (Table G in S1 Text). Evaluation inputs, settings, outputs and verification procedures are archived [18] (S1 File).

### Agreement with independent tool execution

Independent executions used separately built containers with matched tool and library versions, effective inputs, parameters and random seeds. GCtree received the staged aligned FASTA; the other methods received the uploaded tables, unchanged by delimiter normalization. Across all 12 configurations, exported trees had the same rooted topology as independent trees (Robinson–Foulds distance zero over clades of input identifiers), and branch lengths agreed within 10*^−^*^6^. Tool-written trees retained by GCtree, ClonalTree and Dowser also agreed under these criteria.

Selected intermediate and output files were byte-identical, except for a GCtree configuration file’s working-directory line. Independent Dowser execution removed the same sequence as the platform run. ClonalTree also agreed with the published implementation [5]. Comparison procedures and the files assessed are specified in S1 Text (Table K).

### Queued execution and persistent reuse

Three users submitted 16 requests on an isolated deployment with production queue settings and a local mail server. Fifteen runs were created: 13 completed, one failed before method execution and one was cancelled while queued; one request was refused at the hourly limit. Scheduling respected one active run per user and submission order, while up to three users’ runs executed concurrently. Each completed run was submitted once, and no run was left unfinished. Completed and failed runs each generated one email within 15 seconds in this test environment.

After all components restarted, stored datasets and checked artifacts matched their original checksums. Four additional analyses reused stored datasets without re-uploading and retained their own parameters and results. Workload details and case-level outcomes are reported in S1 Text (Table L).

### Workflow effort and timing

One participant, independent of platform development and new to the tools, performed the 12-configuration task three times with each workflow on one Apple-silicon laptop. Every repetition reproduced the reference trees. First use required 20 minutes of active work and 81 manual steps through the platform, versus 27 hours for direct execution, which included learning the tools, writing 422 lines of glue code across eight scripts and correcting 11 failed or inconsistent executions. Subsequent repetitions required 10 minutes through the platform versus 5 minutes to re-run the completed scripts.

Computation and installation were measured separately and were similar in scale between workflows. The observed benefit concerned first-use preparation rather than faster inference; it does not establish time savings for other users or tasks. The protocol, manual steps, errors, queue times and installation measurements are provided in S1 Text (Table M).

### Shared inspection and Sequence Trace

Reconstructions can be inspected side by side (Fig 2). Sequence Trace located GN5SHBT08HNEPD in all four reconstructions of the 43-sequence clone and highlighted its root-to-node path (Fig 3). Five additional queries also matched across the four methods. Corresponding reconstructions and queries are shown in S1 Text (Figs D–L). These examples demonstrate inspection of the tested identifiers, not complete coverage of identifiers held only in mapping artifacts.

**Fig 2.**
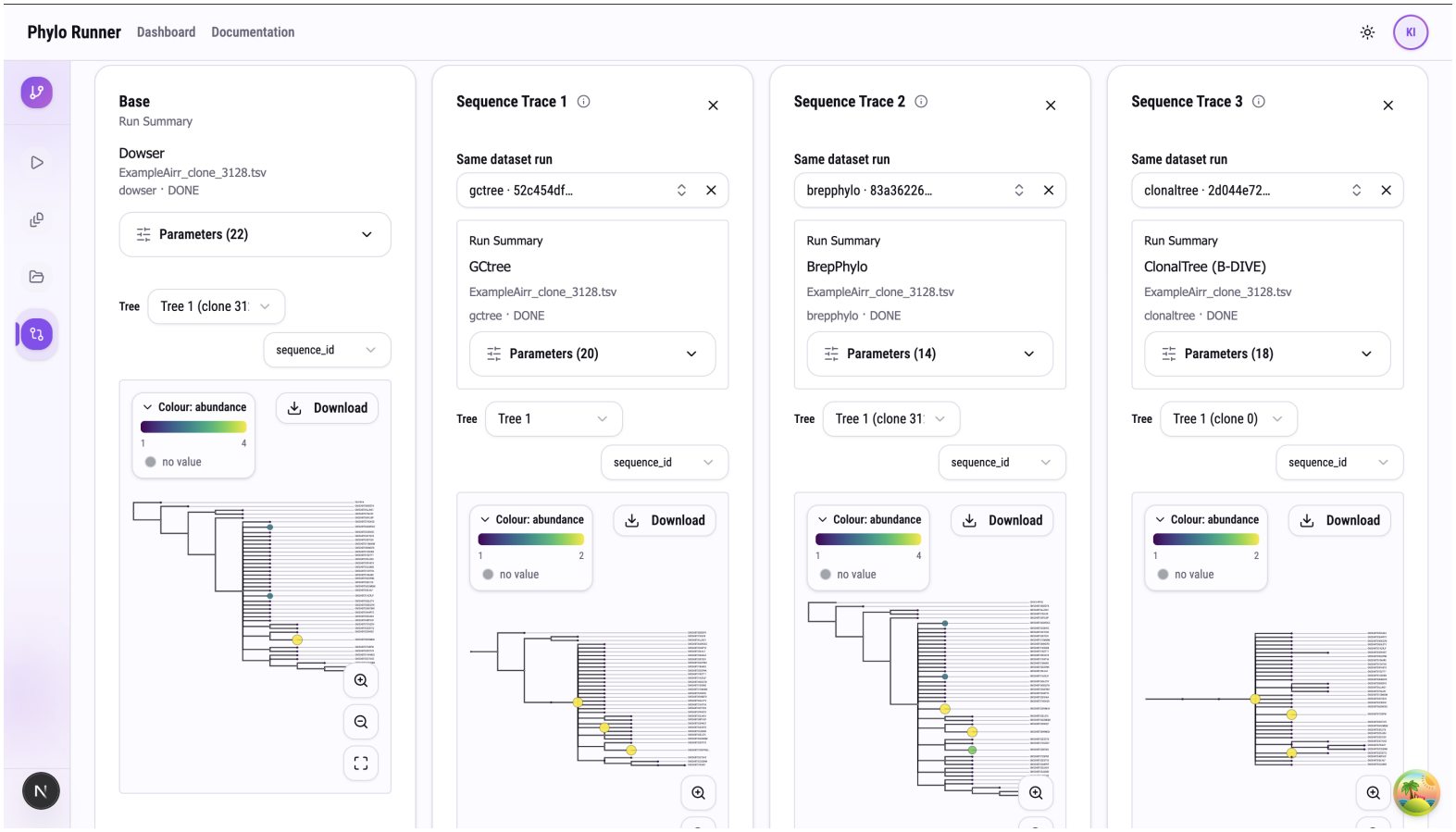
Four reconstructions of one clone in the shared viewer. From left to right, the panels show the Dowser, GCtree, BrepPhylo and ClonalTree reconstructions of ExampleAirr_clone_3128. Nodes are coloured by abundance, and each panel provides method-specific tree selection and display controls.

**Fig 3.**
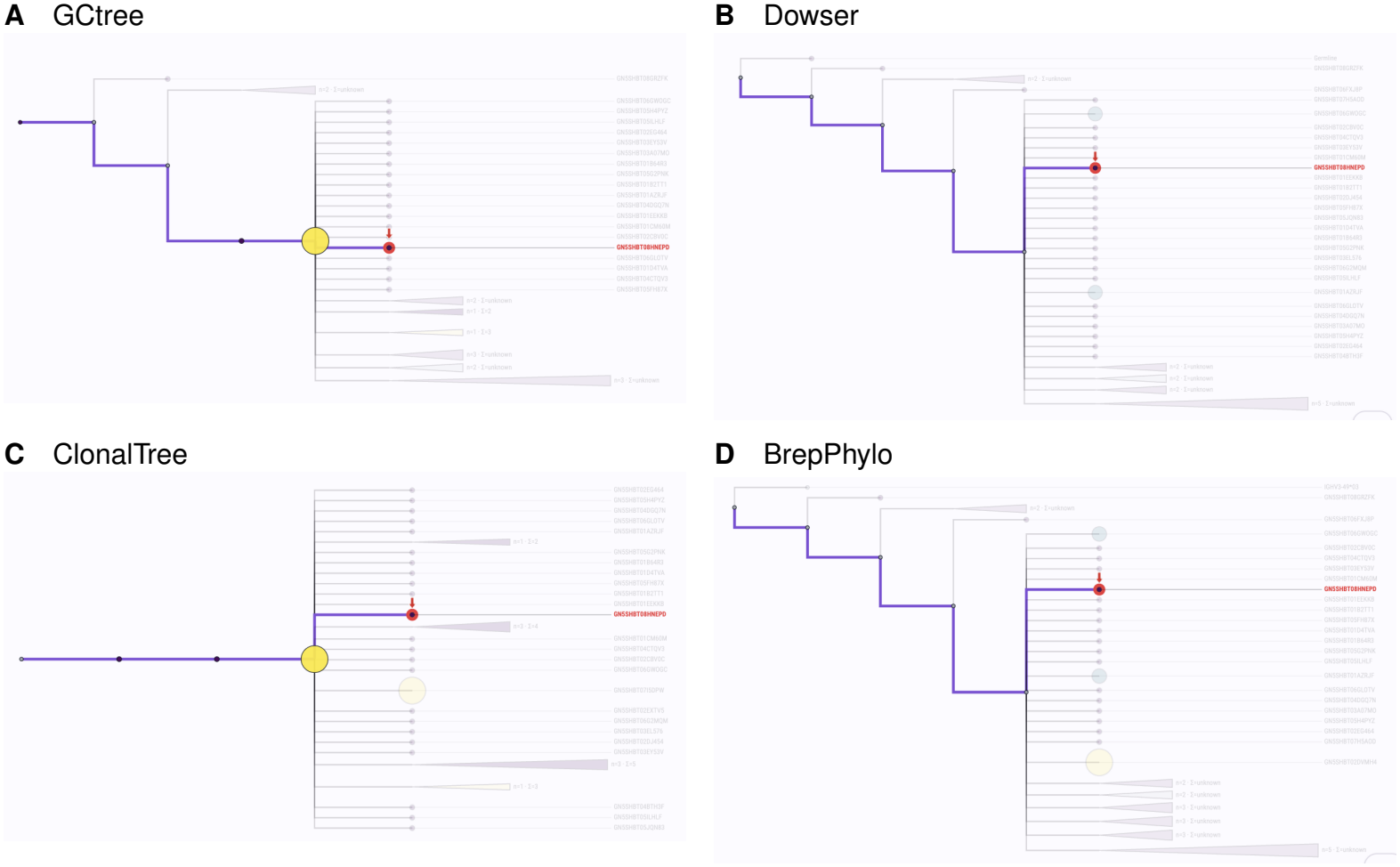
Sequence Trace across four reconstructions. The identifier GN5SHBT08HNEPD was queried in the reconstructions of ExampleAirr_clone_3128 produced by (A) GCtree, (B) Dowser, (C) ClonalTree and (D) BrepPhylo. In each panel, the matched node is marked by a red ring, its path from the root is emphasized, and the other nodes are faded.

### Case study: isotype structure of post-vaccination clones

To illustrate biological use, we examined whether IgA- and IgG-expressing members of individual B-cell clones formed separate groups and how their representation varied across methods. We used Dowser’s ExampleAirr dataset [7], drawn from heavy-chain repertoires sampled after seasonal influenza vaccination [19]. The three largest mixed-class clones sampled seven days after vaccination were clone 3128 (43 sequences; 39 IgA, four IgG), clone 3100 (22; 21 IgG, one IgA) and clone 3170 (13; ten IgG, three IgA).

IgBLAST and Change-O supplied additional annotations required by ClonalTree and BrepPhylo while retaining the original isotypes. Re-annotation preserved alignments and germlines, except that for one sequence of clone 3170, GN5SHBT05JRVYI, IgBLAST reported two equally scoring alleles of the same J gene (IGHJ5*02,IGHJ5*03 where the source table has IGHJ5*02). Comparisons using either J call produced identical assessed outputs in ClonalTree and Dowser; GCtree and BrepPhylo do not use this field. Annotation checks and method settings are documented in S1 Text (Section 4.11).

For each reconstruction, we compared the minimum number of IgA/IgG class changes with 1,000 permutations of isotype labels on the fixed tree. The one-sided test assessed whether observed labels required fewer changes than random labellings. No reconstruction provided evidence of grouping (*p* ≥ 0.69). Clone 3100 contained only one IgA sequence, and all or most permutations matched the observed score, providing little discrimination. Small minority-class counts also limit the other comparisons; large *p*-values do not establish random interspersion.

For clones 3128 and 3100, all four methods required four and one class changes, respectively. Three IgG sequences in clone 3128 and the single IgA sequence in clone 3100 had an identical V(D)J sequence in the other class. Sequence Trace revealed how the methods represented such pairs (Fig 4). The queried IgG2 sequence appeared within a shared genotype node in GCtree and as a separate tip in BrepPhylo. Dowser and ClonalTree retained its identifier in mapping artifacts but did not directly highlight it. Identical sequences with different isotypes are consistent with class switching without a change in the observed V(D)J sequence, but do not establish a unique history or exclude technical artefacts.

**Fig 4.**
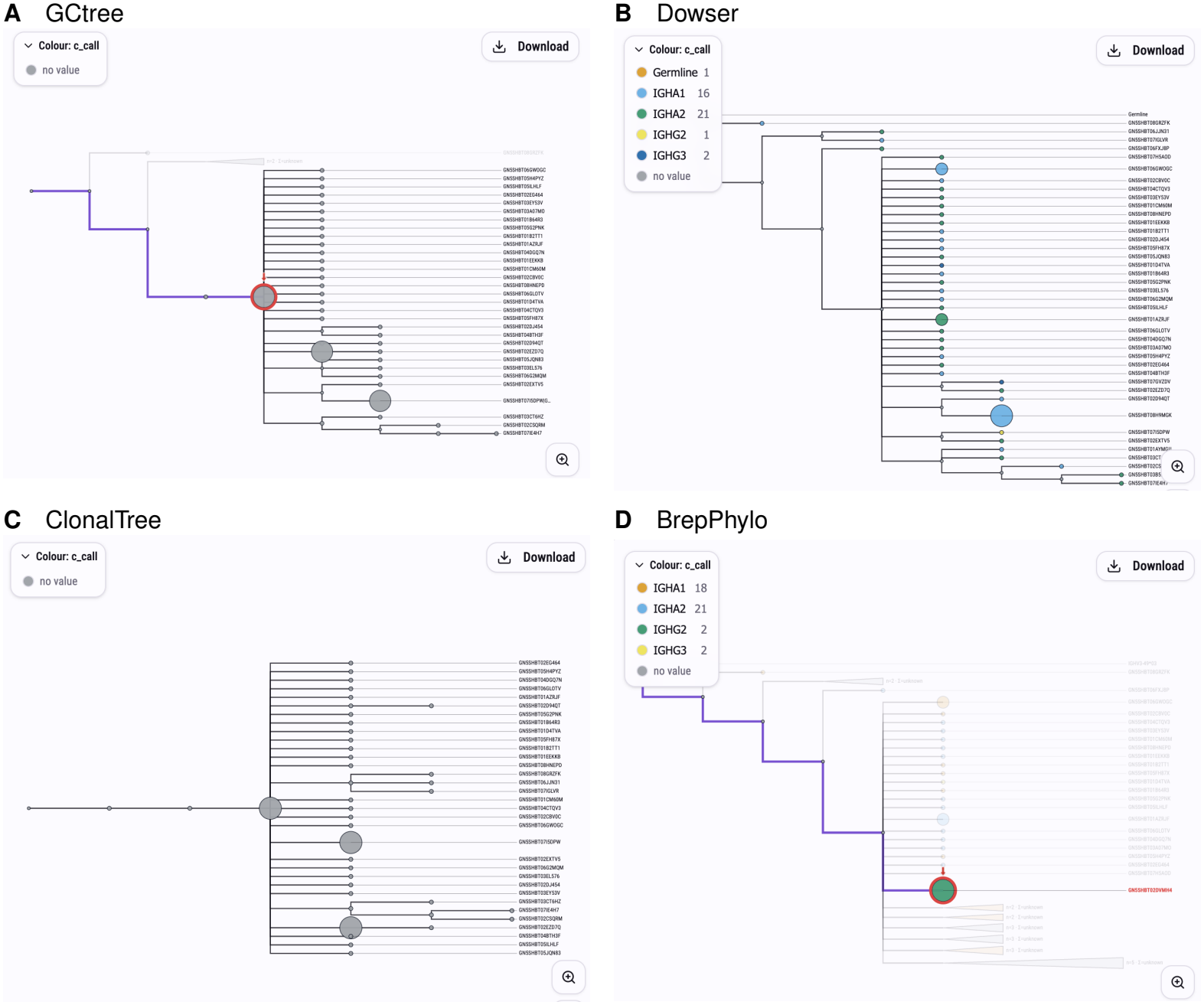
Identical sequences with different isotypes in four reconstructions. Sequence Trace for the IgG2 sequence GN5SHBT02DVMH4 of post-vaccination clone 3128, which has the same V(D)J sequence as the IgA2 sequence GN5SHBT07H5AOD. (A) GCtree represents both sequences in a shared genotype node, which is matched by the search and marked with a red ring. (B) Dowser and (C) ClonalTree fold the IgG2 sequence into the node of its partner, so the current matcher does not highlight a node. (D) BrepPhylo represents the IgG2 sequence as a separate tip, which is matched by the search. Dowser and BrepPhylo nodes are coloured by isotype.

In clone 3170, GCtree and ClonalTree required six class changes, versus three for Dowser and BrepPhylo. These methods differ in their representation of sampled sequences and inferred ancestors. ClonalTree also omitted one ambiguous-base sequence from clone 3100. Without a validated lineage reference, these differences cannot rank reconstruction accuracy. The case study illustrates how shared inspection exposes representational differences relevant to interpretation. Detailed scores, identifier accounting and permutation procedures are provided in S1 Text (Table N).

### Validation and repeatability

Eight fault types, from a missing identifier column to unequal alignment lengths and an empty file, were each tested against the four methods. All 32 resulting cases were rejected before inference: four at upload, 22 by the orchestrator and six by method services. Eleven of the 12 positive configurations retained every input identifier in trees or mapping artifacts. Dowser removed seq137876 from the 236-sequence dataset and reported a warning. Across three repetitions of each configuration (36 runs), exported Newick files were byte-identical within the tested environment. Negative-test records, the identifier accounting and the software environment are documented in S1 Text (Tables H and O).

On a fresh copy of the release commit with all container images rebuilt, the automated suites passed: 126 shared-contract tests, 242 web tests, 1,273 Python tests, 14 end-to-end runs of the four methods, ten browser workflows, the R service suites and 18 system tests under resource limits, crashed services, database restarts and an unavailable mail server. Line-coverage gates were met for every layer, with 51.2–84.5% across layers and 100% for the shared contracts, and the same suites run on GitHub Actions for every push and pull request. Per-layer results and the scope of the security audits are given in S1 Text (Table J). A non-inferential StarTree service demonstrated extension without changes to core result-rendering or data-model components (Table I); this does not establish the integration effort for arbitrary methods.

## Discussion

Phylo-Framework addresses the coordination needed to use heterogeneous lineage-reconstruction tools. Its contribution is a shared workflow around established algorithms: preparing inputs, managing execution, reusing datasets and inspecting results. Agreement with independent runs supports preservation of tree outputs under matched conditions, rather than improved inference accuracy.

The workflow comparison suggests a benefit when researchers first assemble a multi-method analysis. Once scripts exist, direct execution can be efficient for repeated tasks. The appropriate workflow therefore depends on experience, task requirements and existing infrastructure. Evidence from one participant cannot establish general usability or typical time savings; representative-user evaluation would be needed for those claims.

Shared inspection makes differences in sequence representation visible, but does not resolve their biological meaning. A shared uploaded dataset does not guarantee equivalent effective inputs, and observed differences may reflect preprocessing, rooting, node representation or inference assumptions. In the case study, the absence of evidence for isotype grouping neither demonstrated random distribution nor established a switching history. Small minority-class counts and the lack of a validated lineage reference constrain biological conclusions.

The evaluation covers a limited set of single-clonal-family datasets, workload conditions and one computing environment. Whole-repertoire workflows across all four methods were not evaluated. Upstream annotation and clonal grouping remain outside the platform, and structural validation does not establish annotation correctness. Scheduling and local-mail-server tests likewise do not guarantee behaviour under every deployment or external email provider.

Current interface limitations include incomplete tracing of non-representative identifiers stored only in Dowser and ClonalTree mapping artifacts and the absence of native quantitative cross-run comparison. Those identifiers remain available in exported files. The URM organizes heterogeneous results without reconciling differences in alignment, rooting or ancestral-state representation. Users should consider these distinctions when selecting the viewer or exported artifacts for an analytical task.

## Availability and future directions

Phylo-Framework v3.0.0 (commit fd8474e25c4fb0698097ce052af3428e41222138) is available under the MIT licence at https://github.com/ComputImm/Phylo-Framework, with Docker Compose deployment, documentation and issue-tracker support. The archived source is provided as S2 File. Data, run outputs and evaluation materials are deposited at https://doi.org/10.5281/zenodo.23484075 [18] (S1 File); commit identity, checksums and licensing details are given in S1 Text.

A free demonstration at https://phylo.computimm.com/ provides 2 GB per account. It has not been assessed for identifiable or clinical data, which require an appropriately configured institutional environment.

Future work could extend tracing to collapsed-genotype mappings, add an IMGT-to-AIRR adapter that maps existing annotations without inferring missing fields [20], and support quantitative tree- and path-level comparisons that account for input and representation differences. Further methods can be integrated through contracts and the shared service interface, subject to their requirements.

## Supporting information

**S1 Text. Supplementary methods, results and reproducibility details.** Architecture, run lifecycle, input compatibility, validation rules, Unified Result Model, provenance and data model; installation, test data and reproduction of the results; the test datasets; detailed results of all evaluations; software environment; and the reconstructions and Sequence Trace queries of the three test datasets.

**S1 File. Reproducibility archive (`phylo-framework-v3.0.0-reproducibility.zip`).** Test datasets, outputs of all runs, negative tests, verification scripts, test logs and the materials of the four evaluations, with a manifest and checksums; also deposited at https://doi.org/10.5281/zenodo.23484075.

**S2 File. Source code of Phylo-Framework v3.0.0 (`phylo-framework-v3.0.0-source.zip`).** The repository at tag v3.0.0, with its MIT licence and documentation.

